# Spatial Encoding for Continuously Moving Visual Objects is Robust to Spontaneous Attentional Lapses

**DOI:** 10.64898/2026.11.27.769684

**Authors:** Benjamin Lowe, Alexander Sulfaro, Kendall Stead, Anina N. Rich

**Author notes:** **Corresponding Author:** Benjamin Lowe.

## Abstract

Goal-directed behaviour often requires us to pay sustained attention to stimuli within our visual field (e.g., the car in front of you whilst driving). Despite this, transient attentional lapses are common and can sometimes have fatal consequences. The contemporary literature heavily implies that visual processing is impaired during such lapses or when attention is internally directed; however, evidence for this is mostly indirect. Here, we tested this notion using inverted encoding models (IEMs) and electroencephalography (EEG). Human participants (*N* = 27) were tasked with covertly monitoring a stimulus as it moved around fixation. Their attention was randomly probed with subtle targets that needed to be behaviourally localised after each trial. When targets were not detected, ERPs were absent or unreliable, pupil sizes were smaller, and there was Bayesian evidence for low-frequency power (6-8 Hz) increases over posterior sensors. In contrast, when we tested how well the position of the moving stimulus was represented within the multivariate patterns of EEG data using IEMs, the fidelity of these representations shared no relationship with trial-wise target detection. These results suggest that basic sensory encoding of spatial information and position can be remarkably robust to attentional lapses.

## Introduction

Sustained attention to task-relevant stimuli is essential for goal-directed behaviour. This process is inherently effortful and often results in transient attentional lapses away from relevant stimuli towards internal thoughts (“mind wandering”; see Smallwood & Schooler, 2015) or other forms of distraction. In fact, one estimate suggests that we spend almost half of our waking life engaged in stimulus-independent thought (Killingsworth & Gilbert, 2010), highlighting the pervasiveness of these brain states. To date, we do not yet fully understand how attentional lapses impact the encoding of visual stimuli, despite the fatal consequences they can have on tasks that are highly dependent on veridically perceiving the environment (e.g., detecting road hazards whilst driving).

A prominent view is that attentional lapses impair our ability to encode and represent external stimuli. This is because frontoparietal networks that govern cognitive control (Cole & Schneider, 2007; Duncan, 2010, 2013; Posner & Dehaene, 1994) functionally couple (or at least coactivate) with the default mode network when attention is internally directed (Christoff et al., 2009; Kam et al., 2019; Kucyi et al., 2020; Spreng et al., 2010). This presumably occurs at the expense of functional coupling with sensory processing networks (Chun et al., 2011; Cohen et al., 2022; Smallwood et al., 2012; Weissman et al., 2006; Zhou & Lei, 2018), which is thought to bias attentional resources towards internal thoughts over percepts of external stimuli— otherwise known as perceptual decoupling (Schooler et al., 2011; Smallwood et al., 2013).

Some authors extend this perceptual decoupling notion to propose that basic, early-level visual encoding is impaired during attentional lapses (Kam & Handy, 2013; Verschooren & Egner, 2023). Support prominently stems from event-related potential (ERP) studies, which often find that static visual stimuli evoke attenuated neural responses when attention is directed internally (intentionally or otherwise; e.g., Broadway et al., 2015; Kam et al., 2013; Smallwood et al., 2008; Verschooren et al., 2025). Moreover, electrophysiological measures thought to reflect inhibition within visual cortex (e.g., posterior alpha-band oscillations) typically increase moments before participants make errors in vision-based tasks (e.g., Ergenoglu et al., 2004; Mazaheri et al., 2009; O’Connell et al., 2009; van Dijk et al., 2008), or when they “mind wander” (e.g., Arnau et al., 2020; Compton et al., 2019). These insights collectively suggest that the visual system may be less *responsive* to external inputs during attentional lapses (and other forms of internally-directed attention).

That said, it may be premature to use the above findings to suggest that attentional lapses disrupt how well stimuli are encoded. This is because evoked amplitudes do not always reflect the fidelity of content being represented in cortex (e.g., Kok et al., 2012; Stokes et al., 2013). Likewise, steady-state visually-evoked potentials (SSVEPs), which are thought to reflect bottom-up stimulus processing, appear relatively robust to attentional lapses—including when concurrent ERPs are attenuated and/or the power of posterior alpha oscillations is increased (O’Connell et al., 2009; Yang et al., 2022). Thus, whether attentional lapses impede the fidelity of visual codes remains an outstanding question.

Here, we directly tested whether attentional lapses impair the fidelity of stimulus representations within neural activity recorded using EEG. Participants completed a Dynamic Attend and Detect (DAD) task, which required them to covertly monitor a continuously moving stimulus for subtle changes in contrast (target events). The location of these targets had to be reported at the end of each trial, with errors being used to index attentional lapses. Neural representations of stimulus position, aggregated over a short pre-target window, were characterised using inverted encoding models (IEMs; Brouwer & Heeger, 2009, 2011). This approach allowed us to investigate stimulus representations unaffected by sudden stimulus onsets, to mimic the continuous nature of real-life visual environments that require sustained attention (e.g., monitoring the car in front of you).

Contrary to the above-described works, we found no evidence that attentional lapses impair stimulus encoding. This (null finding) occurred despite replicating the usual ERP attenuation and maladaptive power increases, which confirmed that participants were in different brain states between conditions. This dissociation suggests that basic encoding of spatial location is robust to transient attentional lapses.

## Materials and Methods

### Code and Data Accessibility

All code and data will be made available upon publication.

### Participants

Thirty healthy participants were recruited for the experiment in exchange for partial course credit or $55 (AUD). The study was approved by the Macquarie University Human Sciences Ethics Sub-Committee (review reference: 520241317756262), and participants provided informed written consent before commencing the experiment. We excluded one participant due to missing eye tracking data, and two more for error rates > 3 standard deviations from the group mean. Thus, our final sample consisted of 27 right-handed participants (18 women, eight men, and one non-binary person) aged between 18 and 31 years (*M* = 22.44, *SD* = 4.07) with normal or corrected-to-normal vision and no history of neurological disorder.

### Apparatus

We ran the experiment within a darkened and electronically shielded room. Stimuli were presented on a 120 Hz monitor (2560 x 1440 px resolution) using version 2022.2.5 of PsychoPy (Peirce et al., 2019). Participants’ heads were positioned 83 cm from the display (maintained via a headrest). Curry 7 was used to record EEG (1000 Hz sampling rate) from 66 sensors (64 scalp, two mastoid) connected to a SynAmps RT amplifier (Compumedics Neuroscan). Sensors were laid out according to the 10-10 International Standard montage, with AFz and M1 used as the ground and online reference, respectively. Left eye gaze coordinates and pupil size were recorded with an EyeLink 1000 eye tracker (1000 Hz sampling rate; SR Research Ltd).

### Main Task

Depending on session time constraints, participants completed either 288 (*n* = 3) or 336 (*n* = 24) trials of a novel Dynamic Attend and Detect (DAD) task designed to require continuous externally-directed attention over 6-second-long trials (Fig. 1A). Participants were required to covertly monitor a black dot (radius: 0.5° of visual angle) as it moved around a central fixation point (eccentricity: 2° of visual angle; velocity: 180 polar °/s; Fig. 1A). Trials began with the dot onsetting at a random polar position, which then moved clockwise or counterclockwise (balanced across trials). During most trials (83.33%), the dot subtly decreased in contrast for 100 ms (targets) at one of 20 equally spaced positions, which were not made explicit to the participant. Target events were unpredictable, occurring between 0.5 and 5 s from the start of the trial, and were used to probe whether participants were sustaining their attention on the task. After 5.5 s total, the dot stopped moving, and participants used the mouse to move it to the location where the target first appeared. Alternatively, they could report the absence of a target via a button press. The target onset position was then shown (if applicable), along with written feedback (i.e., hit, miss, false alarm, or correct rejection) for 1 s, concluding the trial. Trials where the degree of localisation error exceeded ±60° (polar angle) resulted in “miss” feedback text to discourage guess responses (which proved effective; see Fig. 1B-E).

**Fig. 1.**
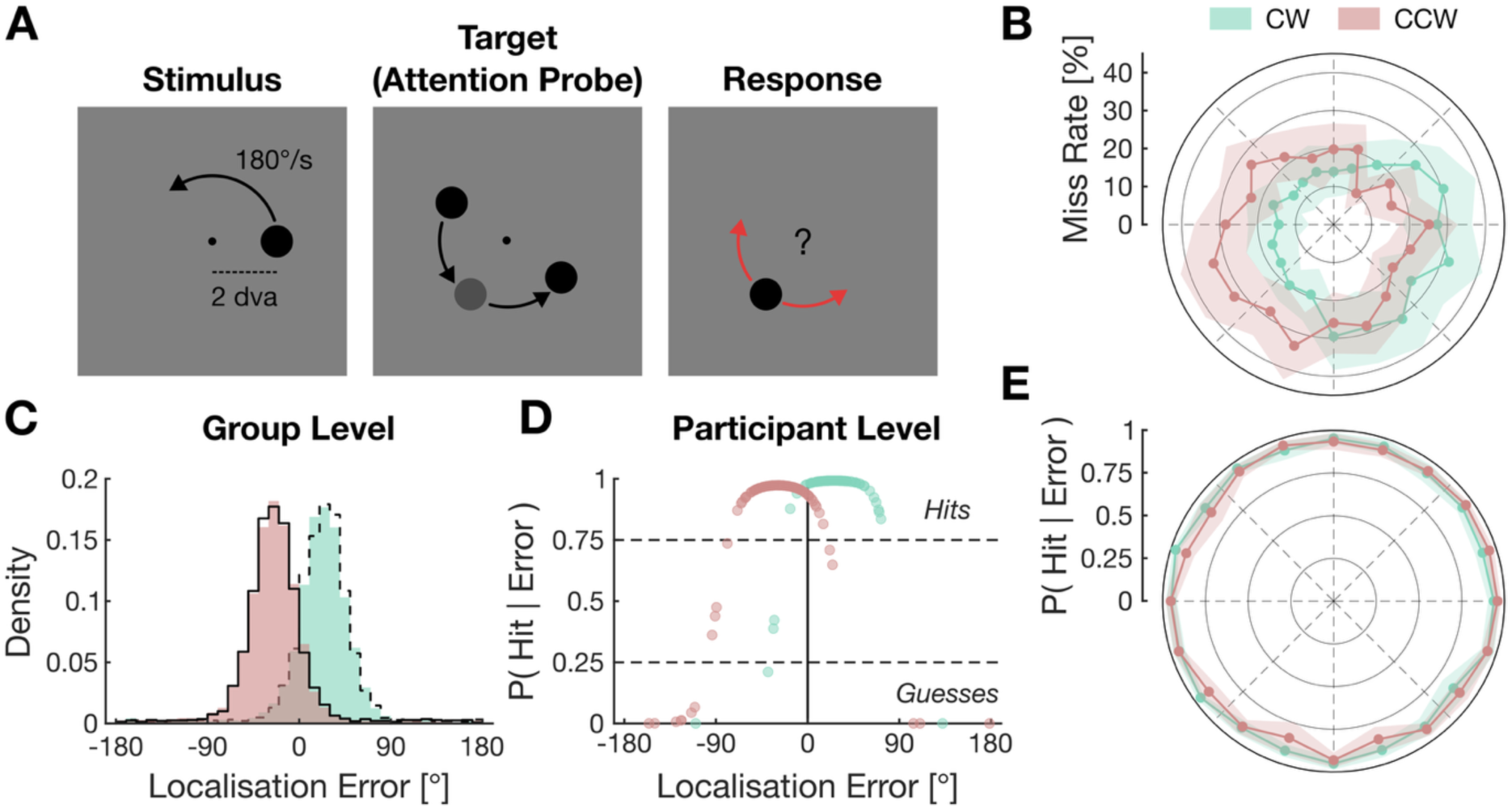
Behavioural data and modelling. **A)** Schematic of the Dynamic Attend and Detect (DAD) task. *Left)* Participants covertly monitored a dot as it rotated around a central fixation point for 5.5 s. *Middle)* Sustained attention on the dot was probed using subtle target “flickers” at a random point during 83.33% of trials. Target intensity was determined using a staircasing protocol. *Right)* At the end of the trial, participants had to indicate the target position using the mouse, or press a button indicating that no target had appeared. Note that here, “dva” corresponds degrees of visual angle. Polar angles are denoted used ° symbol throughout the rest of the figure. Arrows and dashed lines are for illustrative purposes and were not shown to participants. **B)** Miss rates (i.e., incorrectly reporting that a target was absent) as a function of target onset position and rotation direction. Note that these two factors influenced target detection. Shading denotes 95% confidence intervals (*N* = 27). **C)** Histogram of localisation errors pooled across participants. Responses were shifted in the direction of stimulus rotation. The solid and dashed outlines show simulated responses from the mixture models for counterclockwise (CCW) and clockwise (CW) motion, respectively. The close match to the empirical data indicates a good fit. **D)** Trial-wise hit posteriors for an exemplar participant, derived using mixture models fit to their data. The solid vertical line denotes the true target position. Posteriors above 0.75 and below 0.25 were labelled as genuine hits and guesses, respectively. **E)** Hit posteriors derived from the mixture models, plotted using the same conventions shown in **B**. Note that, unlike miss rates, this metric was unaffected by target position and stimulus motion direction.

The central fixation point was black (radius: 0.13° visual angle) but turned red whenever gaze coordinates exceeded the centre pixel by 1.5° (visual angle). Trials in which participants failed to centrally fixate at any point between -150 and 150 ms, relative to target onset, were excluded from all analyses (range: 0-85 trials across participants; *M* = 22.15, *SD* = 21.94).

### Determining Target Intensity

A crucial assumption of our design is that missed targets primarily reflected lapses of attention, rather than insufficient sensory evidence. To ensure this, we individually titrated the intensity of target luminance changes to each participant using two intermixed 2-up-1-down staircase protocols (starting above and below threshold, respectively). Each staircase terminated after six reversals, and the grand average of the last four reversals was used as the target intensity during the main task. Unlike in similar work (e.g., Busch et al., 2009; Busch & VanRullen, 2010), this meant that targets were always presented above threshold detection levels (∼70% detection rate), reducing the likelihood that misses arose from insufficient sensory evidence whilst keeping target salience relatively low. This increased the reliance on sustained attention for target detection. Participants practiced the DAD task both before and after staircasing. Data from staircasing and practice blocks were not analysed.

### Behavioural Modelling

The presence of a target could be met with three qualitatively different types of responses: hits, guesses (where participants chose a random location), and misses (where participants reported that no target was present). We therefore fit the following mixture model to the distribution of localisation errors observed during target-present trials:

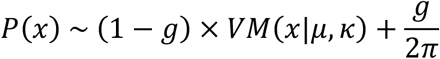

which allowed us to estimate the probability that a given response was a hit vs. guess (Alleman et al., 2024; Bays et al., 2009; Fig. 1D-E). Here, the localisation error magnitude of each response (measured in radians), *x*, is drawn from a probability distribution comprised of a von Mises distribution (centred on *μ*, with concentration *κ*) and a uniform distribution that spans the entire feature space. The von Mises component captures the distribution of localisation errors expected from genuine hits, whilst the uniform component reflects those of guesses (i.e., no relationship between target position and localisation error magnitude). The mixture weight, *g*, effectively quantifies the guess rate and ensures that the density function integrates to 1 between -*π* and *π*.

Because responses were predictably biased by stimulus rotation direction (akin to the flash-grab effect; Cavanagh & Anstis, 2013), this model was fit separately to clockwise and counterclockwise data at the participant level. Specifically, we recovered parameter values that maximised the log-likelihood of the data under the constraints that: *μ* ∈ [-*π*, *π*], *κ* ≥ 0, and *g*∈ [0, 1]. From this, we were able to derive trial-wise posteriors, indexed by *i*, quantifying the probability of a given response reflecting a hit (i.e., being drawn from the von Mises component of the mixed distribution):

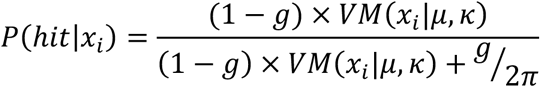

### Behavioural Statistical Analysis

It was important to know whether external stimulus factors influenced behavioural responses, as this would influence how we conduct subsequent neural analyses. Using the BayesFactor R package (version 0.9.12.4.7; Morey & Rouder, 2026), we ran two separate Bayesian 2 x 4 repeated measures ANOVAs (with default Cauchy priors; Rouder et al., 2012) that compared miss rates and hit posteriors as a function of rotation direction (clockwise vs. counterclockwise) and target onset quadrant (top-right vs. top-left vs. bottom-left vs. bottom-right). Inclusion Bayes factor (BF_incl_) values ≥ 3 were interpreted as evidence for an effect (or interaction term), while those ≤ 1/3 were interpreted as evidence for no effect. Values between 1/3 and 3 were considered inconclusive evidence for either hypothesis, with those < 1 being evidence *towards* the null.

### Position Indexing

In addition to the main task, participants were presented with either six (*n* = 3) or seven (*n* = 24) position indexing blocks, which were interleaved with blocks of the main task. These blocks were designed to evoke reliable patterns of neural activity that correlated with stimuli shown in different regions of the visual field, which we used to train forward encoding models (akin to a “localiser”; see Stimulus Position Decoding). Participants viewed rapid serial presentations of a static dot (100 ms onset, 50 ms offset) displayed in one of the 20 equally spaced target positions from the main task. Each position was randomly stimulated 20 times per block (400 trials per block) with the constraint that the same position could not be shown twice in a row. As in the main task, participants needed to centrally fixate throughout the block and were given moment-by-moment feedback concerning their gaze coordinates. No behavioural responses were required during these blocks.

### Preprocessing

We preprocessed the EEG and eye tracking data using MNE-Python (version 1.6.0; Gramfort et al., 2013). First, the continuous data were visually inspected, and noisy sensors were removed and then linearly interpolated using the spherical spline method (Perrin et al., 1989). A maximum of 6 sensors (*M* = 0.67, *SD* = 1.49) underwent this process per participant. We additionally removed the three sensors touching the headrest (Fp1, Fpz, and Fp2), which were not interpolated. Pupil sizes were then linearly interpolated during blink periods. The EEG data were bandpass filtered between 0.1 and 100 Hz, and notch filtered at 50 Hz, using the finite impulse response method. The EEG was then re-referenced to the bipolar difference between mastoid sensors, and then re-referenced again to the average activity across all 60 scalp sensors. Epochs were segmented relative to position indexing stimuli onsets (-100 to 600 ms), main task trial onsets (-1 to 6 s), and target onsets (-2 to 1.5 s). As with behaviour, we excluded all target onset epochs where participants failed to maintain a centralised fixation for any time points ±150 ms relative to target onset, including blinks.

### Trial Categorisation

We reasoned that when mixture model hit posteriors were exceedingly low, it was likely that participants failed to detect targets, making these akin to a miss. As such, we categorised all participant-level trials with posteriors ≤ 0.25 as guesses (*M* = 7.11, *SD* = 5.35), which were then collapsed with misses (i.e., incorrect reports of target absence), to produce “error trials”. This resulted in 27 to 114 error trials (*M* = 61.85, *SD* = 23.58) across participants. By contrast, trials with hit posteriors ≥ 0.75 were categorised as hits. This resulted in 131 to 248 hit trials (*M* = 188.85, *SD* = 30.93) across participants.

### Hit Subsampling

There were substantially more hits than errors per participant. Thus, care was taken to control for confounds arising from unequal trial counts and physical stimulus differences between conditions (i.e., motion direction and target onset location). Specifically, we repeatedly subsampled hits (without replacement) at the participant level such that trial counts and physical stimulus characteristics matched those of error trials. This procedure was repeated 100 times, and for each iteration, condition-specific averages were computed and contrasted within participants (hits minus errors). Participant-level differences were averaged across repeats and entered into our group-level analyses. Note that this only applied to instances where hits and errors were compared—one sample statistics performed on hit data were not subsampled as to not unnecessarily reduce statistical power.

### Univariate Measures

Before testing for attenuated visual encoding under attentional lapses, we first needed to establish whether the target probe validly indexed states of successfully sustained attention. We did this using pre- and post-target univariate comparisons that have previously been shown to covary with these brain states.

#### Target-Evoked ERPs

We first tested for a relationship between behaviour and target-evoked ERPs pooled across a pre-selected subset of 20 posterior sensors (I_z_, O_z-2_, PO_z-8_, and P_z-10_). The rationale here was that if misses genuinely reflected target detection failures, and not systematic reporting errors, the missed target stimuli should not have evoked time-locked neural responses associated with visual awareness (e.g., the visual awareness negativity; see Koivisto & Revonsuo, 2010). To this end, outcome-dependent epochs were baseline-corrected to the average activity recorded 100 to 0 ms before target onset, and then ERPs were estimated using a robust averaging method described by Leonowicz et al. (2005). The corresponding ERPs were compared to zero (i.e., baseline) in a time-resolved manner, and then between hits and error trials.

#### Pre-Target Time-Frequency Decomposition

We also tested whether errors were preceded by spontaneous increases in low-frequency oscillations (e.g., within the alpha band) across posterior sensors (Ergenoglu et al., 2004; Mazaheri et al., 2009; O’Connell et al., 2009; van Dijk et al., 2008). Specifically, the target onset epochs were decomposed into integer frequency representations between 3 and 40 Hz using complex Morlet wavelets (widths linearly spanning 3 to 7 cycles). The corresponding power time-frequency representations (TFRs) were averaged across trials and compared between hits and misses, pooled across the same posterior sensors used during the ERP analysis.

#### Pre-Target Pupillometry

Finally, we compared pre-target pupil sizes between hits and error trials, as pupil size has been shown to decrease during states of internally directed attention (Andrillon et al., 2021; Grandchamp et al., 2014; Konishi et al., 2017; Mittner et al., 2014; Unsworth

& Robison, 2016). Values were averaged from -500 to 0 ms relative to target onset before contrasting hit and miss data.

#### Multivariate Analyses: Stimulus Position Decoding

In our main analysis, we directly tested whether stimulus encoding is attenuated during attentional lapses using inverted encoding models (IEMs) to reconstruct moment-by-moment stimulus positions from the EEG data (Brouwer & Heeger, 2009, 2011; Sprague et al., 2018). Specifically, we defined a forward model that describes how activity across a subset of hypothetical neural populations (called “channels”) maps onto neural data recorded at the scalp. Our model contained 20 channels, characterised by basis functions that were separately tuned to each position stimulated during PI blocks:

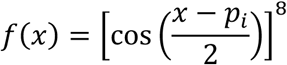

Here, *p_i_* denotes the channels preferred location in radians (which corresponds to a stimulated retinal position during PI blocks). Note that any continuous position value could be expressed as a weighted sum of these 20 channel activations, which were equally spaced across the feature space.

For each time point, channel activations were concatenated across trials to form the matrix **C** (20 channels × *n* trials), which was applied to the following linear system:

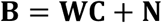

Here, **W** contains a series of spatial weights (*m* sensors × 20 channels) that linearly map the modelled channel responses onto the demeaned EEG data contained within **B** (*m* sensors × *n* trials), plus residual error, **N**. By *inverting* this model on left-out data, **B***_test_*, one can reconstruct the underlying channel activity from EEG recorded at the scalp, **Ĉ**. Note that spatial weights were approximated using a beamforming approach that accounts for the high covariance in neighbouring sensors—which has been explained in detail within previous M/EEG works (e.g., Harrison et al., 2023; Kok et al., 2017; Mostert et al., 2015; Smout et al., 2019). This resulted in a channel filter matrix, **V**, which had the same dimensionality as **W**. Thus, rather than reconstructing **Ĉ** via strict mathematical model inversion, we instead used the following system:

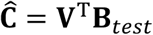

#### Model Validation

We first tested whether we could reliably decode position-dependent stimulus representations from the position indexing EEG data. We did this using 5-fold cross-validation on these data in a time-resolved manner, where **V** was iteratively fit using 80% of the data and **Ĉ** was reconstructed from the remaining 20%. Decoding performance was quantified by converting the trial-wise channel responses to a polar point estimate, calculated as the argument of a weighted circular sum:

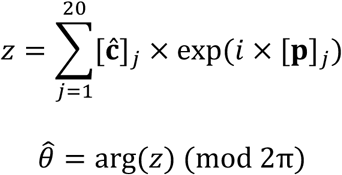

Here, **ĉ** corresponds to the vector of channel responses estimated for a given trial (i.e., a column within **Ĉ**), and **p** is the vector of polar positions (in radians) that each channel is tuned to within the forward model—which is multiplied by an imaginary operator, *i*. The angular similarity between the estimated polar position, *θ̂*, and true polar position, *θ*, was then used to measure trial-wise decoding performance:

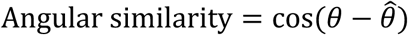

This ranged from -1 (opposite angle) to 1 (correct angle), with chance at zero.

This analysis was temporally generalised (King & Dehaene, 2014), meaning that models trained on each time point were inverted on the left-out data across all time points, resulting in temporal generalisation matrices (TGMs). We only used posterior sensors (same as those used during the univariate analyses) because the position signals being decoded should theoretically arise from early visual cortex. The appropriateness of these topographic locations was validated using a whole-scalp, qualitative searchlight analysis (searchlight size of five sensors) at each time point along the TGM diagonal (i.e., when training and test times were equivalent).

#### Cross-Decoding Main Task Data

After validating the above encoding models, we used them to cross-decode the (smoothly moving) position of the main task stimulus. Specifically, we used models trained on position indexing data evoked from 100 to 150 ms post stimulus onset, as this corresponded to the time at which a relatively sustained position representation peaked within the training set (see Results). The cross-decoded reconstructions were then averaged over training times (i.e., 100 to 150 ms post stimulus onset), resulting in trial-wise spatiotemporal maps that quantified how each of the IEM channels responded as the stimulus rotated around fixation (Patel et al., 2026; Turner et al., 2023, 2025). We aligned these matrices such that trial and target onsets corresponded to a polar position of 0°, and then derived trial-wise angular similarity scores (in place of decoding accuracy) using the equations described above.

Note that the reconstructed responses were highly sensitive to outliers, so participant-level maps were visualised using the median across trials (mean-derived maps are visualised within Fig. S1). Participant-level point estimates of stimulus position and angular similarity (which was used for statistic inference) were always averaged over trials, akin to a typical decoding analysis.

### Statistical Inference

Except for behavioural data, all hypotheses were tested using single-sample Bayesian t-tests (Rouder et al., 2009) using version 0.9.12-4.7 of the BayesFactor R package (Morey & Rouder, 2026). As recommended by Teichmann et al. (2022), one-tailed tests employed a half-Cauchy prior with default width (*r* = 0.707) and a null interval between δ = 0 and δ = 0.5. Similarly, two-tailed tests employed a full Cauchy prior with default width and a null interval between δ = -0.5 and δ = 0.5. Bayes factors for the alternative hypothesis (BF_10_) were interpreted using the same conventions described above (see Behavioural Statistical Analysis).

We additionally ran null hypothesis tests using cluster-level inference on TFR and TGM data, which is more conventional within the neuroimaging literature (Friston et al., 1996; Maris & Oostenveld, 2007). Specifically, we generated non-parametric null distributions of maximum cluster sizes using two-tailed single-sample t-tests on shuffled data (1000 permutations), with a cluster-defining threshold of *p* < 0.01. Afterwards, we identified cluster sizes within our unshuffled data that were larger than the 95th percentile of the null distribution. These were interpreted as significant at a family-wise error rate of 0.05.

## Results

### Behavioural Results

#### Missed Targets were Influenced by External Factors

Participants missed (i.e., incorrectly reported the absence of) targets for both clockwise (*M* = 20.51%, *SD* = 9.12%) and counterclockwise (*M* = 22.48%, *SD* = 8.25%) motion directions. Note that as we only analysed trials where central fixation was maintained during target onset, misses cannot be attributed to blinks or saccades.

Miss rates depended on the target location, and surprisingly, this interacted with motion direction (interaction BF_incl_ = 4.45×10^4^; Fig. 1B). In short, miss rates tended to be larger in the left hemifield when the stimulus moved counterclockwise and larger in the right hemifield when the stimulus moved clockwise (simple effects detailed in Table S1). Because of this, care needed to be taken for subsequent analyses so that potential differences between hits and misses could not be attributed to where targets were located, nor to the motion direction of the stimulus (see Hit Subsampling in Methods and Materials). Nonetheless, participants hit many more targets than they missed, suggesting that they could successfully complete the task across the entire visual field.

#### Target Localisation was Precise Across the Visual Field

Mixture modelling showed that guess rates, *g*, were low for both clockwise (*M* = 0.06; *SD* = 0.04) and counterclockwise (*M* = 0.06; *SD* = 0.06) motion directions. Indeed, trial-wise hit posteriors showed no main effect of motion direction (BF_incl_ = 0.23) or quadrant (BF_incl_ = 0.23), and these factors did not interact (BF_incl_ = 0.3; Fig. 1E). Thus, behavioural responses suggest that participants were able to clearly see the target stimulus and retain its location when reporting its presence, regardless of where it was on the display. This increases our confidence that the miss rates reported above reflect a genuine failure to detect targets—which we infer is due to a lapse in sustained attention.

### Univariate EEG and Eye Tracking Results

#### Targets Only Evoked a Neural Response When Detected

As expected, ERP responses to targets were only observed during hit trials (Fig. 2A). Most prominent was a negative deflection from ∼170 to 350 ms, which was followed by inconclusive evidence for a positive deflection from ∼600 ms. By contrast, Bayes factors supported the null hypothesis across effectively all time points for erroneous trials (misses + guesses), suggesting that targets did not evoke a neural response when they were not detected. Subsampled statistical comparisons of the differences between the two waveforms corroborated these findings, albeit with smaller effect windows. Namely the two waveforms meaningfully differed from ∼225 to 300 ms and ∼575 to 650 ms, respectively. Like with our behavioural results, this suggests that errors reflected a genuine failure to detect targets.

**Figure 2.**
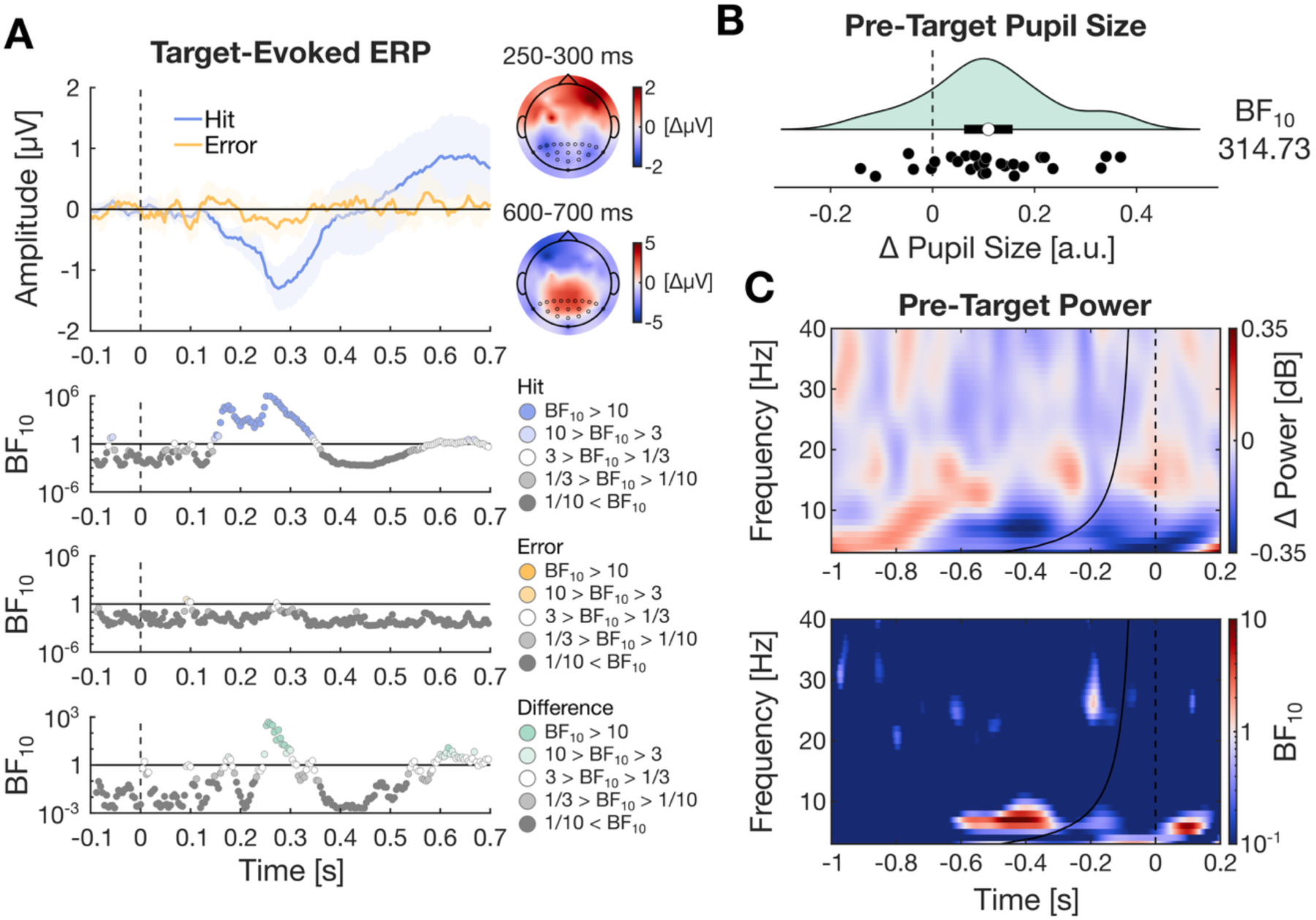
Univariate results relative to target onset. **A)** ERP responses to targets during hit and error (miss + guess) trials. Target onset is marked by the dashed vertical line. Shading denotes 95% confidence intervals (*N* = 27). The top two Bayes factors subplots quantify two-tailed evidence for amplitude differences from zero over time. The bottom subplot quantifies two-tailed evidence for differences between subsampled hits and errors. Qualitative whole-scalp topographies show scalp-wide subsampled differences in evoked activity between conditions, averaged over 250 to 300 ms (top) and 600 to 700 ms (bottom). The sensors used to generate ERPs are shown within each topography. Note that these are the same sensors used across all neural analyses. **B)** Subsampled differences in pupil size between conditions (hits minus errors), averaged over a 500 ms window before target onset. The individual dots denote participant-level averages. The white dot and horizontal line depict the sample mean and confidence interval, respectively. **C)** The top image depicts pre-target permutated differences in oscillatory power between conditions (subsampled hits minus errors). The corresponding cell-wise Bayes factors are shown in the bottom image. The dashed vertical line indicates target onset. The solid black line indicates the temporal smearing boundary.

#### Different Neurophysiological States Preceded Hits vs. Errors

We found that pupil sizes were larger before target onsets during hit vs. erroneous trials (Fig. 2B). There was also Bayesian evidence that posterior oscillatory power was smaller for hits vs. erroneous across many TFR cells during this time period (BF_10_ ≥ 3; Fig. 2C). These increases were clustered within high theta and low alpha frequencies (6-8 Hz), from approximately -600 to -300 ms relative to target onset. However, the *size* of this cluster was not significant under a non-parametric null distribution (*p*_FWER_ = 0.336), tempering our confidence in this effect. Regardless, these data (particularly those concerning pupil size) and the above ERP results suggest that participants were occupying different neurophysiological states when targets were detected vs. when they were not. Critically, these differences can be clearly interpreted as being internally driven because all contrasts controlled for physical stimulus characteristics and trial numbers.

### Multivariate EEG Results

#### Reconstructed Encoding Responses Tracked Stimulus Position

Having established that participants were in different physiological (and presumably cognitive) states when they detected targets vs. when they made errors, we turned to our main research question: whether attentional lapses affected visual encoding of ongoing stimuli. To do this, we first trained a series of IEMs on neural data evoked by the static PI stimuli in different locations (Fig. 3A-B). Using a cross-validation protocol, we established that stimuli in different positions reliably activated the correct model channels (Fig. 3C-D), with time-resolved accuracy metrics showing two decoding peaks within ∼150 ms of visual stimulation (Fig. 3E). Interestingly, a temporal generalisation of this analysis revealed that the position information was anti-correlated across these peaks (blue off-diagonal TGM cells within Fig. 3F).

**Figure 3.**
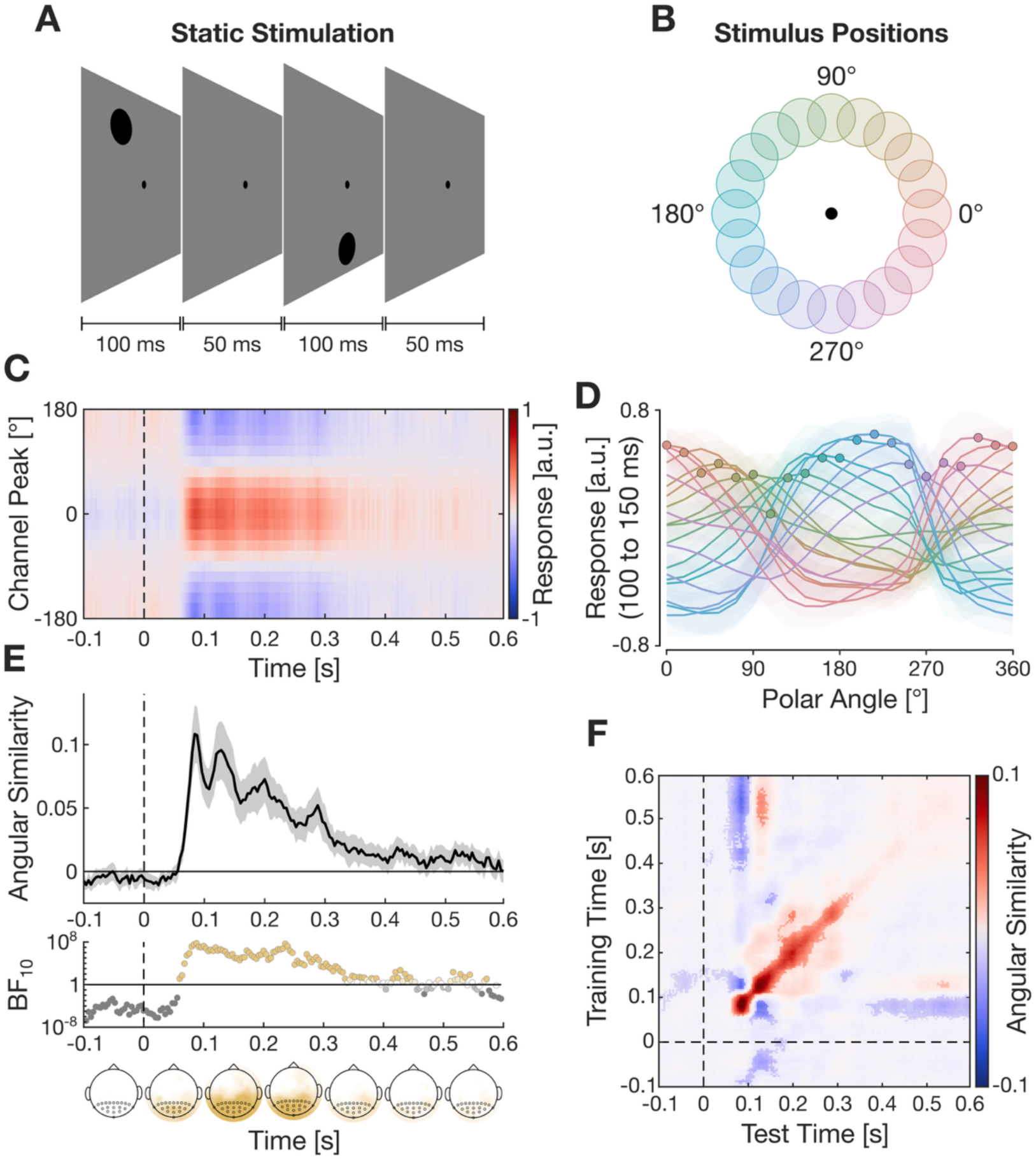
Static position indexing results. **A)** Schematic of the position indexing protocol. Static stimuli were pseudorandomly presented across the 20 locations targets could appear in during the main task. **B)** Positions shown to participants (drawn to scale). The black dot represents the central fixation point. **C)** Aligned and averaged reconstructed channel responses relative to stimulus onset. **D)** Reconstructed channel responses to each of the positions shown in **B**, averaged from 100 to 150 ms. Coloured circles index the location that each channel was tuned to within the forward encoding model. Note that the reconstructed channel responses roughly peak at these positions. Shading denotes 95% confidence intervals (*N* = 27). **E)** Decoding performance (measured as angular similarity) derived from the reconstructed channel responses. Shading denotes 95% confidence intervals. Bayes factors quantify the one-tailed difference from chance decoding (i.e., zero) over time. The qualitative searchlight results, averaged over 100 ms time windows relative to stimulus onset, highlight that these signals were most prominent across posterior sensors. The sensors used for all other decoding analyses are shown within each topography. **F)** Temporal generalisation of the analysis shown in **E**. Significant clusters are indicated by colour saturation (*p*_FWER_ = 0.05). Cell-wise Bayes factors are shown within the Fig. S2.

We then used these same position indexing-trained models to cross-decode stimulus location from EEG data recorded during the main task. Indeed, the reconstructed responses tracked the stimulus location as it moved around fixation (Fig. 4). Converting these time-resolved responses to an angular similarity metric showed a clear peak in decoding accuracy from ∼100 ms after stimulus onset, which then stabilised at above-chance levels until the end of the trial. Similar to previous work (Patel et al., 2026; Turner et al., 2023, 2025), this confirmed that our IEMs could reconstruct neural codes that tracked the moving stimulus position during the main task.

**Figure 4.**
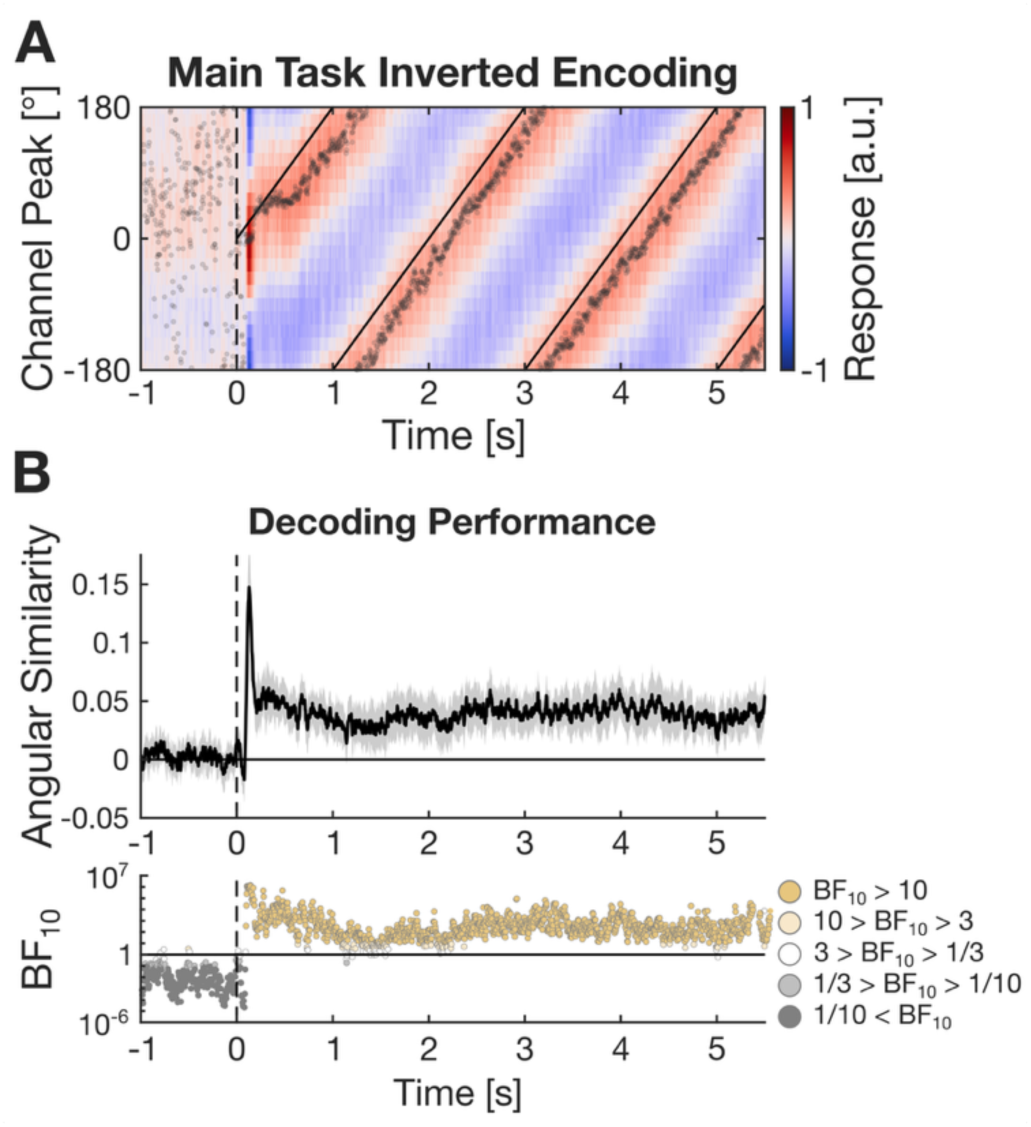
Mapping the position of moving main task stimuli. **A)** Time-resolved reconstructed channel responses aligned to trial onset. Scatter points show the circular grand-averaged point estimates of stimulus position derived from the reconstructed channel responses. The solid diagonal lines plot the true location of the stimulus at each time point. **B)** Angular similarity (decoding performance) between the estimated and true dot location at each time point. Shading denotes 95% confidence intervals (*N* = 27). Bayes factors quantify one-tailed evidence for above-chance decoding performance (i.e., angular similarity greater than zero).

#### Reconstructed Position Representations were Robust to Attentional Lapses

Our main analysis directly compared the fidelity of neural representations between states of sustained attention (hits) and attentional lapse (errors). As above, we reconstructed position representations of the moving main task stimulus, this time relative to target onset, and split trials by behavioural performance (hits vs. errors). Given that the above-reported univariate analyses suggested that participants were in different states between outcomes during the pre-target window, we temporally averaged these responses from -500 to 0 ms relative to target onset, which resulted in tuning curves that peaked behind the true location of the dot (Fig. 5). Channel responses were more variable across participants before errors than hits, which we suspect is a consequence of trial number differences between conditions. That said, the corresponding angular similarity scores were above chance for both hit and error trials. Critically, they did not differ between conditions (note that trial numbers and physical stimulus characteristics were equalised for the comparison; see Hit Subsampling). Time-resolved decoding results largely mirrored these trends; however, with much lower signal-to-noise than when the same data were temporally averaged (see Fig. S3). Thus, we found no evidence that the fidelity of (position-based) neural representations is affected by attentional lapses.

**Figure 5.**
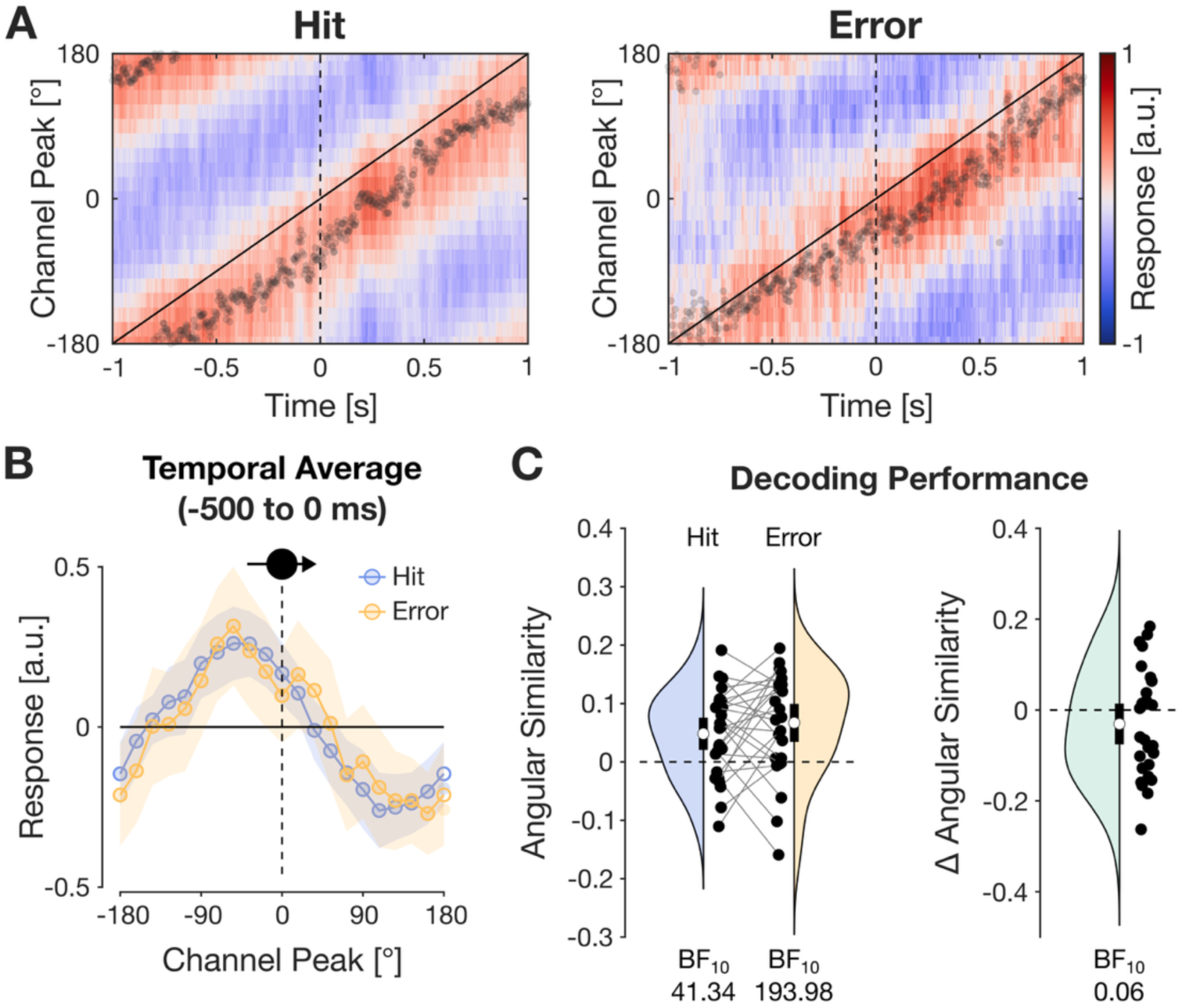
Outcome-dependent position representations. **A)** Time-resolved reconstructed channel responses aligned to target onset, split by whether targets were detected (i.e., hit vs. error trials). Scatter points show the grand-averaged point estimates of stimulus position derived from the reconstructed channel responses. The solid diagonal lines plot the true location of the stimulus at each time point. **B)** Reconstructed responses were realigned so that the IEM channel tuned for 0° corresponded to the true stimulus position, and then the responses temporally averaged over -500 to 0 ms (relative to target onset). Shading denotes 95% confidence intervals (*N* = 27). **C)** Angular similarity scores derived from the reconstructed responses shown in **B**. *Left)* The individual dots denote participant-level averages, with lines connecting data belonging to the same participant. Bayes factors quantify one-tailed evidence for above-chance angular similarity scores. *Right)* The individual dots denote participant-level differences in angular similarity between outcomes (subsampled hit minus error trials). The Bayes factor quantifies (the lack of) evidence for a two-tailed difference between conditions. The white dots and vertical lines in both subplots depict the sample mean and confidence interval, respectively.

## Discussion

We demonstrate that basic spatial encoding of a moving stimulus is robust to attentional lapses. Participants covertly monitored a continuously moving dot for targets that they needed to localise at the end of each trial. Behavioural errors were used to index attentional lapses, and univariate measures (ERP responses, pupillometry, and time-resolved oscillatory power) confirmed that participants were in different physiological states between correct and erroneous trials. Despite this, the moving position of the stimulus could still be reconstructed from independently trained IEMs during states of attentional lapse, and there was Bayesian evidence for no difference in decoding accuracy between correct and erroneous trials. These data provide evidence against theories of attentional lapse and mind wandering that assert that basic visual encoding is impaired during these brain states (Kam et al., 2022; Kam & Handy, 2013; Verschooren et al., 2026).

### Univariate Measures Demarcated Attentional Lapses

Behavioural errors (i.e., miss and guess responses) were substantially less common than hits, but were influenced by target location and stimulus motion. Specifically, participants tended to miss more targets in the left visual field when the stimulus moved counterclockwise, whilst tending to miss more right visual field targets when the stimulus moved clockwise. As such, all comparisons between hit and error data were conducted in a manner that controlled for target location and stimulus motion, meaning that any differences observed must have been internally driven.

Targets only evoked ERP responses when they were correctly detected. Evidence for differences between hit and error trials emerged from ∼250 ms post target onset, characterised by a negative deflection during hit trials. This closely matches the description of the visual awareness negativity (VAN), which is argued to be the earliest ERP component that indexes subjective visual awareness (see Koivisto & Revonsuo, 2010). There were also later differences from ∼600 ms, where hit waveforms were positive; however, evidence here was much weaker than for the VAN. Indeed, late positivity differences often follow the VAN, though they tend to onset earlier (e.g., Busch et al., 2009; Busch & VanRullen, 2010; Eklund & Wiens, 2018; Koivisto et al., 2008). Overall, ERPs suggested that genuine detection failures drove errors.

Building on this, pre-target pupil sizes were larger for hit relative to error trials. This effect is commonly found in attentional lapse and mind wandering studies (Andrillon et al., 2021; Grandchamp et al., 2014; Konishi et al., 2017; Mittner et al., 2014; Unsworth & Robison, 2016)—possibly reflecting lower arousal levels during error trials (Unsworth & Robison, 2016; Wang et al., 2018). This lines up with the fact that we found cell-wise Bayesian evidence for maladaptive increases in low-frequency oscillations across posterior sensors during the same window. Interestingly, this was clustered within high-theta band frequencies (6-8 Hz), rather than those in the alpha band—as is more typical for target detection failures (e.g., Ergenoglu et al., 2004; Mazaheri et al., 2009; O’Connell et al., 2009; van Dijk et al., 2008). Whilst we had no *a priori* predictions concerning theta power, previous work has shown that slow wave activity tends to increase across posterior sites during states of reduced arousal and mind wandering (Andrillon et al., 2021; Braboszcz & Delorme, 2011; Comsa et al., 2019), further suggesting that participants were in different states between hit and error trials. That said, it is important to note that the size of this cluster was not significant under a null hypothesis testing paradigm, which does temper our interpretation of these TFR data.

Overall, the ERP, pupil size, and, to a smaller extent, TFR data converge on the notion that participants were occupying different neurophysiological states between hit and error trials. We next turn to whether these states affected stimulus encoding.

### Multivariate Spatial Codes are Robust to Attentional Lapses

A key distinction between our study and most previous work was the use of multivariate pattern analysis and continuously moving visual stimulation. To elaborate, the effects of attentional lapses (and internally-directed attention more broadly) on visual encoding have predominantly been investigated by contrasting the amplitude of ERPs evoked by static stimuli that suddenly onset within the visual field (e.g., Broadway et al., 2015; Kam et al., 2013; Smallwood et al., 2008; Verschooren et al., 2025). These univariate studies found neural responses are attenuated when attention is (intentionally or otherwise) internally vs. externally directed. This has led some to propose that visual processing must therefore be impaired under transient states of internally-directed attention (Kam & Handy, 2013; Verschooren & Egner, 2023).

It is important to note, however, that the univariate amplitude of a neural response says little about the content being represented in cortex. For instance, the underlying multivariate patterns of neural activity (however small) may still represent content that is meaningfully coupled with the external environment (e.g., Kok et al., 2012; Stokes et al., 2013). Thus, whilst the visual system (and brain more generally) may be less *responsive* to external input during an attentional lapse, the *content* being encoded could still reflect the external environment with the same accuracy as that achieved during states of successfully sustained attention. Indeed, that is what our data suggest.

Whilst neural representations of (at least basic spatial) features in the external environment may be maintained during attentional lapse, these data do not challenge the more general notion that lapses can give rise to perceptual decoupling (Schooler et al., 2011; Smallwood et al., 2013). By design, we indexed attentional lapses using erroneous behavioural reports, meaning that the trials being compared were inherently split by whether the visual environment was veridically perceived. Instead, we propose that attentional lapses *gate* the recurrent communication of visual information with higher-order brain areas important for cognitive control—possibly through transient changes in functional connectivity. This contrasts with the view that these brain states *impair* early-level stimulus encoding itself.

Recent selective attention work shows that both attended and ignored visual information are comparably coded during the initial stages of stimulus processing (i.e., before 250 ms post-stimulus onset for static stimuli; Moerel et al., 2022, 2024), with preferential coding for attended stimuli occurring only after it is also coded in higher-order control areas (Goddard et al., 2022). Applying this to attentional lapses would suggest that these brain states decouple higher-order and/or frontoparietal control codes from external input so that internal thoughts can be better represented. Under this view, low-level codes remain intact; however, they would not be communicated upstream to control networks.

This account aligns with data reported in a recent preprint by Corriveau et al. (2026), who decoded both high-level (complex image categories) and low-level (grating orientations) static stimulus representations from EEG recorded during a sustained attention task. While *high-level* visual codes were degraded during attentional lapses, this occurred from ∼250 ms post stimulus onset, which, as mentioned above, coincides with when attended information reaches higher-order control networks. By contrast, *low-level* code fidelity remained robust to attentional lapses, corroborating our results reported in the present study.

Finally, there is an interesting distinction between our current visual-focused findings and previous data reported by our group (Karimi-Rouzbahani et al., 2021; Lowe, Woolgar, et al., 2026). These studies show that reductions in multivariate decoding accuracy *can* reliably index errors before they occur in a Multiple Object Monitoring (MOM) task. However, unlike the present study, the neural signals being classified covaried with task demands (e.g., time until a response was required). Thus, whilst attentional lapses can be classified from neural data, the present study suggests that the distinction between error and hit trials is not visual.

### Expectation as Compensation?

Stimulus expectations reliably influence visual encoding (e.g., Kok et al., 2012, 2017; Lowe et al., 2023; Lowe, Yamamoto, et al., 2026; Moore et al., 2024; Turner et al., 2023, 2025). In fact, Ekman et al. (2017) showed that neural populations in visual cortex anticipate the position of peripherally presented stimuli when they are shown in predictable sequences. Critically, this anticipatory coding does not require attention and can even occur in the absence of stimulation.

It is conceivable that the visual system anticipated the moment-by-moment position of stimuli shown in our study, given that this source of information was fully predictable after the second frame of each trial. If this occurred, the lack of any difference between hit and error trials (Fig. 5C) may have been due to these anticipatory codes compensating for otherwise attenuated visual input during states of attentional lapse. Whilst this is possible, the same argument cannot account for the null effects of attentional lapses on low-level visual encoding in the above-described preprint (Corriveau et al., 2026), nor SSVEP work similarly claiming that basic visual processing is robust to attentional lapses (O’Connell et al., 2009; Yang et al., 2022). We are therefore hesitant to conclude that expectations were compensating for attenuated sensory input in the context of our study; however, this remains an empirical question for future research.

## Conclusion

Here, we show that basic spatial encoding is robust to attentional lapses—indexed by errors in a novel dynamic task. These data are inconsistent with theoretical accounts proposing that (early-level) visual encoding is attenuated when attention is internally directed. This corroborates recent work showing that orientation encoding is also robust to attentional lapses (Corriveau et al., 2026), suggesting this could be a general finding for low-level visual information. The next step, then, is to investigate how attentional lapses impede this information from entering awareness and/or being communicated with higher-order brain networks important for cognitive control.

## Acknowledgements

We would like to acknowledge that the research conducted for this study took place on Wallumattagal land. We further thank all participants for their efforts during data collection. This work was supported by an Australian Research Council Discovery Project grant (DP220101067) and Future Fellowship (FT230100119) awarded to ANR.

## References

Alleman, M., Panichello, M., Buschman, T. J., & Johnston, W. J. (2024). The neural basis of swap errors in working memory. Proceedings of the National Academy of Sciences, 121(33), e2401032121. 10.1073/pnas.2401032121

Andrillon, T., Burns, A., Mackay, T., Windt, J., & Tsuchiya, N. (2021). Predicting lapses of attention with sleep-like slow waves. Nature Communications, 12(1), 3657. 10.1038/s41467-021-23890-7

Arnau, S., Löffler, C., Rummel, J., Hagemann, D., Wascher, E., & Schubert, A.-L. (2020). Inter-trial alpha power indicates mind wandering. Psychophysiology, 57(6), e13581. 10.1111/psyp.13581

Bays, P. M., Catalao, R. F. G., & Husain, M. (2009). The precision of visual working memory is set by allocation of a shared resource. Journal of Vision, 9(10), 7. 10.1167/9.10.7

Braboszcz, C., & Delorme, A. (2011). Lost in thoughts: Neural markers of low alertness during mind wandering. NeuroImage, 54(4), 3040–3047. 10.1016/j.neuroimage.2010.10.008

Broadway, J. M., Franklin, M. S., & Schooler, J. W. (2015). Early event-related brain potentials and hemispheric asymmetries reveal mind-wandering while reading and predict comprehension. Biological Psychology, 107, 31–43. 10.1016/j.biopsycho.2015.02.009

Brouwer, G. J., & Heeger, D. J. (2009). Decoding and Reconstructing Color from Responses in Human Visual Cortex. Journal of Neuroscience, 29(44), 13992– 14003. 10.1523/JNEUROSCI.3577-09.2009

Brouwer, G. J., & Heeger, D. J. (2011). Cross-orientation suppression in human visual cortex. Journal of Neurophysiology, 106(5), 2108–2119. 10.1152/jn.00540.2011

Busch, N. A., Dubois, J., & VanRullen, R. (2009). The Phase of Ongoing EEG Oscillations Predicts Visual Perception. Journal of Neuroscience, 29(24), 7869–7876. 10.1523/JNEUROSCI.0113-09.2009

Busch, N. A., & VanRullen, R. (2010). Spontaneous EEG oscillations reveal periodic sampling of visual attention. Proceedings of the National Academy of Sciences, 107(37), 16048–16053. 10.1073/pnas.1004801107

Cavanagh, P., & Anstis, S. (2013). The flash grab effect. Vision Research, 91, 8–20. 10.1016/j.visres.2013.07.007

Christoff, K., Gordon, A. M., Smallwood, J., Smith, R., & Schooler, J. W. (2009). Experience sampling during fMRI reveals default network and executive system contributions to mind wandering. Proceedings of the National Academy of Sciences, 106(21), 8719–8724. 10.1073/pnas.0900234106

Chun, M. M., Golomb, J. D., & Turk-Browne, N. B. (2011). A Taxonomy of External and Internal Attention. Annual Review of Psychology, 62, 73–101. 10.1146/annurev.psych.093008.100427

Cohen, D., Nakai, T., & Nishimoto, S. (2022). Brain networks are decoupled from external stimuli during internal cognition. NeuroImage, 256, 119230. 10.1016/j.neuroimage.2022.119230

Cole, M. W., & Schneider, W. (2007). The cognitive control network: Integrated cortical regions with dissociable functions. NeuroImage, 37(1), 343–360. 10.1016/j.neuroimage.2007.03.071

Compton, R. J., Gearinger, D., & Wild, H. (2019). The wandering mind oscillates: EEG alpha power is enhanced during moments of mind-wandering. Cognitive, Affective, & Behavioral Neuroscience, 19(5), 1184–1191. 10.3758/s13415-019-00745-9

Comsa, I. M., Bekinschtein, T. A., & Chennu, S. (2019). Transient Topographical Dynamics of the Electroencephalogram Predict Brain Connectivity and Behavioural Responsiveness During Drowsiness. Brain Topography, 32(2), 315–331. 10.1007/s10548-018-0689-9

Corriveau, A., Tian, D., Chidharom, M., Vogel, E. K., & Rosenberg, M. D. (2026). Degraded neural representations foreshadow failures of sustained attention (p. 2026.09.21.753248). bioRxiv. 10.64898/2026.09.21.753248

Duncan, J. (2010). The multiple-demand (MD) system of the primate brain: Mental programs for intelligent behaviour. Trends in Cognitive Sciences, 14(4), 172–179. 10.1016/j.tics.2010.01.004

Duncan, J. (2013). The Structure of Cognition: Attentional Episodes in Mind and Brain. Neuron, 80(1), 35–50. 10.1016/j.neuron.2013.09.015

Eklund, R., & Wiens, S. (2018). Visual awareness negativity is an early neural correlate of awareness: A preregistered study with two Gabor sizes. Cognitive, Affective, & Behavioral Neuroscience, 18(1), 176–188. 10.3758/s13415-018-0562-z

Ekman, M., Kok, P., & de Lange, F. P. (2017). Time-compressed preplay of anticipated events in human primary visual cortex. Nature Communications, 8(1), 15276. 10.1038/ncomms15276

Ergenoglu, T., Demiralp, T., Bayraktaroglu, Z., Ergen, M., Beydagi, H., & Uresin, Y. (2004). Alpha rhythm of the EEG modulates visual detection performance in humans. Cognitive Brain Research, 20(3), 376–383. 10.1016/j.cogbrainres.2004.03.009

Friston, K. J., Holmes, A., Poline, J.-B., Price, C. J., & Frith, C. D. (1996). Detecting Activations in PET and fMRI: Levels of Inference and Power. NeuroImage, 4(3), 223–235. 10.1006/nimg.1996.0074

Goddard, E., Carlson, T. A., & Woolgar, A. (2022). Spatial and Feature-selective Attention Have Distinct, Interacting Effects on Population-level Tuning. Journal of Cognitive Neuroscience, 34(2), 290–312. 10.1162/jocn_a_01796

Gramfort, A., Luessi, M., Larson, E., Engemann, D. A., Strohmeier, D., Brodbeck, C., Goj, R., Jas, M., Brooks, T., Parkkonen, L., & Hämäläinen, M. (2013). MEG and EEG data analysis with MNE-Python. Frontiers in Neuroscience, 7. 10.3389/fnins.2013.00267

Grandchamp, R., Braboszcz, C., & Delorme, A. (2014). Oculometric variations during mind wandering. Frontiers in Psychology, 5. 10.3389/fpsyg.2014.00031

Harrison, W. J., Bays, P. M., & Rideaux, R. (2023). Neural tuning instantiates prior expectations in the human visual system. Nature Communications, 14(1), 5320. 10.1038/s41467-023-41027-w

Kam, J. W. Y., & Handy, T. C. (2013). The neurocognitive consequences of the wandering mind: A mechanistic account of sensory-motor decoupling. Frontiers in Psychology, 4. 10.3389/fpsyg.2013.00725

Kam, J. W. Y., Lin, J. J., Solbakk, A.-K., Endestad, T., Larsson, P. G., & Knight, R. T. (2019). Default network and frontoparietal control network theta connectivity supports internal attention. Nature Human Behaviour, 3(12), 1263–1270. 10.1038/s41562-019-0717-0

Kam, J. W. Y., Mittner, M., & Knight, R. T. (2022). Mind-wandering: Mechanistic insights from lesion, tDCS, and iEEG. Trends in Cognitive Sciences, 26(3), 268–282. 10.1016/j.tics.2021.12.005

Kam, J. W. Y., Xu, J., & Handy, T. C. (2013). I don’t feel your pain (as much): The desensitizing effect of mind wandering on the perception of others’ discomfort. Cognitive, Affective, & Behavioral Neuroscience, 14(1), 286–296. 10.3758/s13415-013-0197-z

Karimi-Rouzbahani, H., Woolgar, A., & Rich, A. N. (2021). Neural signatures of vigilance decrements predict behavioural errors before they occur. eLife, 10, e60563. 10.7554/eLife.60563

Killingsworth, M. A., & Gilbert, D. T. (2010). A Wandering Mind Is an Unhappy Mind. Science, 330(6006), 932–932. 10.1126/science.1192439

King, J.-R., & Dehaene, S. (2014). Characterizing the dynamics of mental representations: The temporal generalization method. Trends in Cognitive Sciences, 18(4), 203–210. 10.1016/j.tics.2014.01.002

Koivisto, M., Lähteenmäki, M., Sørensen, T. A., Vangkilde, S., Overgaard, M., & Revonsuo, A. (2008). The earliest electrophysiological correlate of visual awareness? Brain and Cognition, 66(1), 91–103. 10.1016/j.bandc.2007.05.010

Koivisto, M., & Revonsuo, A. (2010). Event-related brain potential correlates of visual awareness. Neuroscience & Biobehavioral Reviews, Special Section: Developmental Determinants of Sensitivity and Resistance to Stress: A Tribute to Seymour “Gig” Levine, 34(6), 922–934. 10.1016/j.neubiorev.2009.12.002

Kok, P., Jehee, J. F. M., & de Lange, F. P. (2012). Less Is More: Expectation Sharpens Representations in the Primary Visual Cortex. Neuron, 75(2), 265–270. 10.1016/j.neuron.2012.04.034

Kok, P., Mostert, P., & de Lange, F. P. (2017). Prior expectations induce prestimulus sensory templates. Proceedings of the National Academy of Sciences, 114(39), 10473–10478. 10.1073/pnas.1705652114

Konishi, M., Brown, K., Battaglini, L., & Smallwood, J. (2017). When attention wanders: Pupillometric signatures of fluctuations in external attention. Cognition, 168, 16–26. 10.1016/j.cognition.2017.06.006

Kucyi, A., Daitch, A., Raccah, O., Zhao, B., Zhang, C., Esterman, M., Zeineh, M., Halpern, C. H., Zhang, K., Zhang, J., & Parvizi, J. (2020). Electrophysiological dynamics of antagonistic brain networks reflect attentional fluctuations. Nature Communications, 11(1), 325. 10.1038/s41467-019-14166-2

Leonowicz, Z., Karvanen, J., & Shishkin, S. L. (2005). Trimmed estimators for robust averaging of event-related potentials. Journal of Neuroscience Methods, 142(1), 17–26. 10.1016/j.jneumeth.2004.07.008

Lowe, B. G., Robinson, J. E., Yamamoto, N., Hogendoorn, H., & Johnston, P. (2023). Same but different: The latency of a shared expectation signal interacts with stimulus attributes. Cortex, 168, 143–156. 10.1016/j.cortex.2023.08.004

Lowe, B. G., Woolgar, A., Smit, S., & Rich, A. N. (2026). Using EEG to detect lapses in sustained attention to moving stimuli. Cortex, 195, 1–14. 10.1016/j.cortex.2025.12.002

Lowe, B. G., Yamamoto, N., Robinson, J., & Johnston, P. (2026). The latency of a domain-general visual surprise signal is attribute dependent. Cortex, 194, 96–106. 10.1016/j.cortex.2025.11.007

Maris, E., & Oostenveld, R. (2007). Nonparametric statistical testing of EEG- and MEG-data. Journal of Neuroscience Methods, 164(1), 177–190. 10.1016/j.jneumeth.2007.03.024

Mazaheri, A., Nieuwenhuis, I. L. C., van Dijk, H., & Jensen, O. (2009). Prestimulus alpha and mu activity predicts failure to inhibit motor responses. Human Brain Mapping, 30(6), 1791–1800. 10.1002/hbm.20763

Mittner, M., Boekel, W., Tucker, A. M., Turner, B. M., Heathcote, A., & Forstmann, B. U. (2014). When the Brain Takes a Break: A Model-Based Analysis of Mind Wandering. Journal of Neuroscience, 34(49), 16286–16295. 10.1523/JNEUROSCI.2062-14.2014

Moerel, D., Grootswagers, T., Robinson, A. K., Shatek, S. M., Woolgar, A., Carlson, T. A., & Rich, A. N. (2022). The time-course of feature-based attention effects dissociated from temporal expectation and target-related processes. Scientific Reports, 12(1), 6968. 10.1038/s41598-022-10687-x

Moerel, D., Rich, A. N., & Woolgar, A. (2024). Selective attention and decision-making have separable neural bases in space and time. The Journal of Neuroscience, e0224242024. 10.1523/JNEUROSCI.0224-24.2024

Moore, M. J., Robinson, A. K., & Mattingley, J. B. (2024). Expectation Modifies the Representational Fidelity of Complex Visual Objects. Imaging Neuroscience, 2, 1–14. 10.1162/imag_a_00083

Morey, R. D., & Rouder, J. N. (2026). BayesFactor: Computation of Bayes Factors for Common Designs. https://github.com/richarddmorey/bayesfactor

Mostert, P., Kok, P., & de Lange, F. P. (2015). Dissociating sensory from decision processes in human perceptual decision making. Scientific Reports, 5(1), 18253. 10.1038/srep18253

O’Connell, R. G., Dockree, P. M., Robertson, I. H., Bellgrove, M. A., Foxe, J. J., & Kelly, S. P. (2009). Uncovering the Neural Signature of Lapsing Attention: Electrophysiological Signals Predict Errors up to 20 s before They Occur. Journal of Neuroscience, 29(26), 8604–8611. 10.1523/JNEUROSCI.5967-08.2009

Patel, J., Turner, W., Nagel, H., Jarvis, M., Robinson, A. K., & Hogendoorn, H. (2026). More than meets the eye? Differential neural offset encoding of occluded objects. (V84z5_v1). PsyArXiv. https://osf.io/preprints/psyarxiv/v84z5_v1/

Peirce, J., Gray, J. R., Simpson, S., MacAskill, M., Höchenberger, R., Sogo, H., Kastman, E., & Lindeløv, J. K. (2019). PsychoPy2: Experiments in behavior made easy. Behavior Research Methods, 51(1), 195–203. 10.3758/s13428-018-01193-y

Perrin, F., Pernier, J., Bertrand, O., & Echallier, J. F. (1989). Spherical splines for scalp potential and current density mapping. Electroencephalography and Clinical Neurophysiology, 72(2), 184–187. 10.1016/0013-4694(89)90180-6

Posner, M. I., & Dehaene, S. (1994). Attentional networks. Trends in Neurosciences, 17(2), 75–79. 10.1016/0166-2236(94)90078-7

Rouder, J. N., Morey, R. D., Speckman, P. L., & Province, J. M. (2012). Default Bayes factors for ANOVA designs. Journal of Mathematical Psychology, 56(5), 356–374. 10.1016/j.jmp.2012.08.001

Rouder, J. N., Speckman, P. L., Sun, D., Morey, R. D., & Iverson, G. (2009). Bayesian t tests for accepting and rejecting the null hypothesis. Psychonomic Bulletin & Review, 16(2), 225–237. 10.3758/PBR.16.2.225

Schooler, J. W., Smallwood, J., Christoff, K., Handy, T. C., Reichle, E. D., & Sayette, M. A. (2011). Meta-awareness, perceptual decoupling and the wandering mind. Trends in Cognitive Sciences, 15(7), 319–326. 10.1016/j.tics.2011.05.006

Smallwood, J., Beach, E., Schooler, J. W., & Handy, T. C. (2008). Going AWOL in the Brain: Mind Wandering Reduces Cortical Analysis of External Events. Journal of Cognitive Neuroscience, 20(3), 458–469. 10.1162/jocn.2008.20037

Smallwood, J., Brown, K., Baird, B., & Schooler, J. W. (2012). Cooperation between the default mode network and the frontal–parietal network in the production of an internal train of thought. *Brain Research*, The Cognitive Neuroscience of Thought, 1428, 60–70. 10.1016/j.brainres.2011.03.072

Smallwood, J., & Schooler, J. W. (2015). The Science of Mind Wandering: Empirically Navigating the Stream of Consciousness. Annual Review of Psychology, 66(Volume 66, 2015), 487–518. 10.1146/annurev-psych-010814-015331

Smallwood, J., Tipper, C., Brown, K., Baird, B., Engen, H., Michaels, J. R., Grafton, S., & Schooler, J. W. (2013). Escaping the here and now: Evidence for a role of the default mode network in perceptually decoupled thought. NeuroImage, 69, 120–125. 10.1016/j.neuroimage.2012.12.012

Smout, C. A., Tang, M. F., Garrido, M. I., & Mattingley, J. B. (2019). Attention promotes the neural encoding of prediction errors. PLOS Biology, 17(2), e2006812-.

Sprague, T. C., Adam, K. C. S., Foster, J. J., Rahmati, M., Sutterer, D. W., & Vo, V. A. (2018). Inverted Encoding Models Assay Population-Level Stimulus Representations, Not Single-Unit Neural Tuning. eNeuro, 5(3). 10.1523/ENEURO.0098-18.2018

Spreng, R. N., Stevens, W. D., Chamberlain, J. P., Gilmore, A. W., & Schacter, D. L. (2010). Default network activity, coupled with the frontoparietal control network, supports goal-directed cognition. NeuroImage, 53(1), 303–317. 10.1016/j.neuroimage.2010.06.016

Stokes, M. G., Kusunoki, M., Sigala, N., Nili, H., Gaffan, D., & Duncan, J. (2013). Dynamic Coding for Cognitive Control in Prefrontal Cortex. Neuron, 78(2), 364–375. 10.1016/j.neuron.2013.01.039

Teichmann, L., Moerel, D., Baker, C., & Grootswagers, T. (2022). An Empirically Driven Guide on Using Bayes Factors for M/EEG Decoding. Aperture Neuro, 2, 1–10. 10.52294/ApertureNeuro.2022.2.MAOC6465

Turner, W., Blom, T., & Hogendoorn, H. (2023). Visual information Is predictively encoded in occipital alpha/low-beta oscillations. The Journal of Neuroscience, 43(30), 5537–5545. 10.1523/JNEUROSCI.0135-23.2023

Turner, W., Sexton, C., Johnson, P. A., Wilson, E. M., & Hogendoorn, H. (2025). Predictable motion is progressively extrapolated across temporally distinct processing stages in the human visual cortex. PLOS Biology, 23(5), e3003189. 10.1371/journal.pbio.3003189

Unsworth, N., & Robison, M. K. (2016). Pupillary correlates of lapses of sustained attention. Cognitive, Affective, & Behavioral Neuroscience, 16(4), 601–615. 10.3758/s13415-016-0417-4

van Dijk, H., Schoffelen, J.-M., Oostenveld, R., & Jensen, O. (2008). Prestimulus oscillatory activity in the alpha band predicts visual discrimination ability. The Journal of Neuroscience: The Official Journal of the Society for Neuroscience, 28(8), 1816–1823. 10.1523/JNEUROSCI.1853-07.2008

Verschooren, S., & Egner, T. (2023). When the mind’s eye prevails: The Internal Dominance over External Attention (IDEA) hypothesis. Psychonomic Bulletin & Review, 30(5), 1668–1688. 10.3758/s13423-023-02272-8

Verschooren, S., Egner, T., & Aly, M. (2026). *Competition, concurrence, and cooperation between external and internal attention* (Ry94x_v1). PsyArXiv. https://osf.io/preprints/psyarxiv/ry94x_v1/

Verschooren, S., Vermeylen, L., Boeve, S., & Pourtois, G. (2025). Perceptual Decoupling Underlies Internal Shielding Benefit during Switches between External and Internal Attention: Evidence from Early Sensory Event-related Potential Components. Journal of Cognitive Neuroscience, 37(10), 1666– 1684. 10.1162/jocn_a_02329

Wang, C.-A., Baird, T., Huang, J., Coutinho, J. D., Brien, D. C., & Munoz, D. P. (2018). Arousal Effects on Pupil Size, Heart Rate, and Skin Conductance in an Emotional Face Task. Frontiers in Neurology, 9. 10.3389/fneur.2018.01029

Weissman, D. H., Roberts, K. C., Visscher, K. M., & Woldorff, M. G. (2006). The neural bases of momentary lapses in attention. Nature Neuroscience, 9(7), 971–978. 10.1038/nn1727

Yang, H., Paller, K. A., & van Vugt, M. (2022). The steady state visual evoked potential (SSVEP) tracks “sticky” thinking, but not more general mind-wandering. Frontiers in Human Neuroscience, 16. 10.3389/fnhum.2022.892863

Zhou, X., & Lei, X. (2018). Wandering Minds with Wandering Brain Networks. Neuroscience Bulletin, 34(6), 1017–1028. 10.1007/s12264-018-0278-7

