## Supplementary Material for "Spatial Encoding for Continuously Moving Visual Objects is Robust to Spontaneous Attentional Lapses"

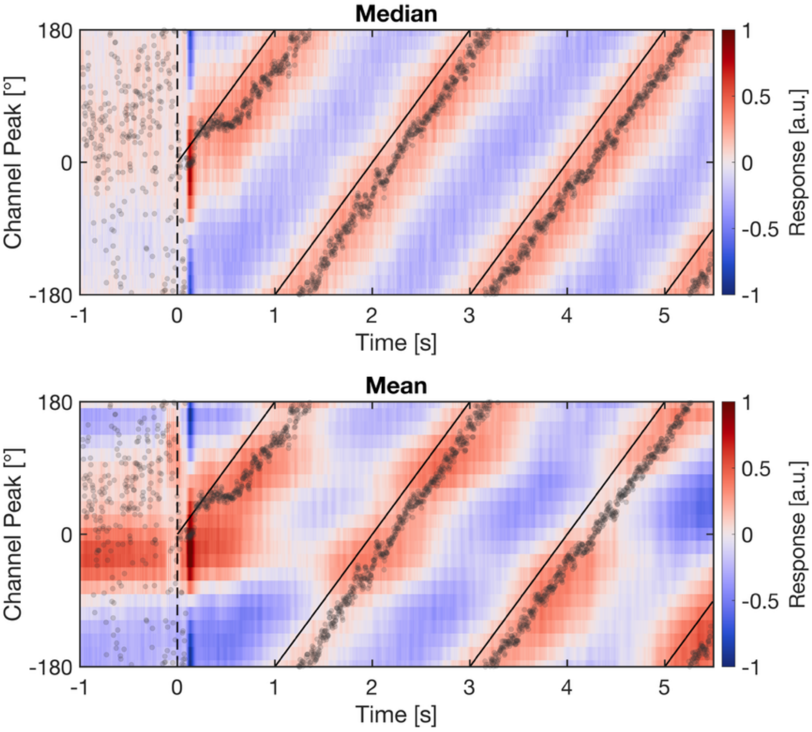


**Figure S1. Reconstructed responses from trial-wise medians vs. means.** The main text depicted reconstructed responses derived from inverted encoding models. We noticed that these were highly sensitive to outliers when averaging across trials at the participant level (bottom subplot). As such, we took the *median* reconstructed response across trials within each participant. These medians were then averaged at the group level. Note that this was purely done for visualisation purposes as our decoding accuracy metric (angular similarity) was still averaged across trials within each participant—akin to standard decoding analyses.

**Table S1**
**Post Hoc Comparisons – Miss Rate ~ Direction * Quadrant**

| Condition 1 | Condition 2 | $BF_{10}$ |
| --- | --- | --- |
| Clockwise, Top Left | Counterclockwise, Top Left | **23.87** |
| | Clockwise, Top Right | **9.29** |
| | Clockwise, Bottom Left | 0.47 |
| | Clockwise, Bottom Right | **200.2** |
| Counterclockwise, Top Left | Counterclockwise, Top Right | 0.96 |
| | Counterclockwise, Bottom Left | 2.28 |
| | Counterclockwise, Bottom Right | **0.2** |
| Clockwise, Top Right | Counterclockwise, Top Right | **7.29** |
| | Clockwise, Bottom Left | 1.55 |
| | Clockwise, Bottom Right | 0.51 |
| Counterclockwise, Top Right | Counterclockwise, Bottom Left | **83.84** |
| | Counterclockwise, Bottom Right | **3.45** |
| Clockwise, Bottom Left | Counterclockwise, Bottom Left | **144.15** |
| | Clockwise, Bottom Right | **53.44** |
| Counterclockwise, Bottom Left | Counterclockwise, Bottom Right | 2.71 |
| Clockwise, Bottom Right | Counterclockwise, Bottom Right | 2.14 |

*Note.* $BF_{10}$ values were derived via two-tailed Bayesian t-tests (default prior width, no null interval) between each condition in a given row. Values with interpretable evidence for either the alternative ($BF \geq 3$) or null ($BF \leq 1/3$) are in bold font.

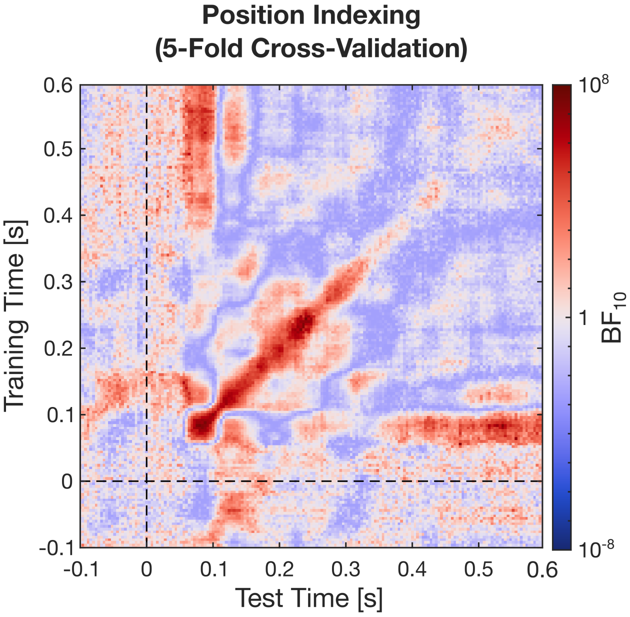


**Figure S2. Bayes factors for position indexing temporal generalisation analysis.** The Bayes factors quantify two-tailed evidence for a difference in decoding performance from chance (i.e., zero) within each cell of the cross-validated temporal generalisation analysis ($N = 27$). Dashed lines denote stimulus onset.

### Time-Resolved Angular Similarity Scores Relative to Target Onset

The outcome-dependent angular similarity scores reported in the main text were derived *after* each trial-level reconstructed response was realigned and temporally averaged from -500 to 0 ms (relative to target onset). This was done because the time-resolved values were highly noisy, resulting in a moderate proportion of pre-target time points lacking conclusive evidence for or against a difference between hit and error trials (see Fig. S3). Note, however, that the time-resolved results still largely converge with our findings reported in the main text (i.e., no evidence for a difference in decoding performance between hit and error trials), albeit with less signal-to-noise.

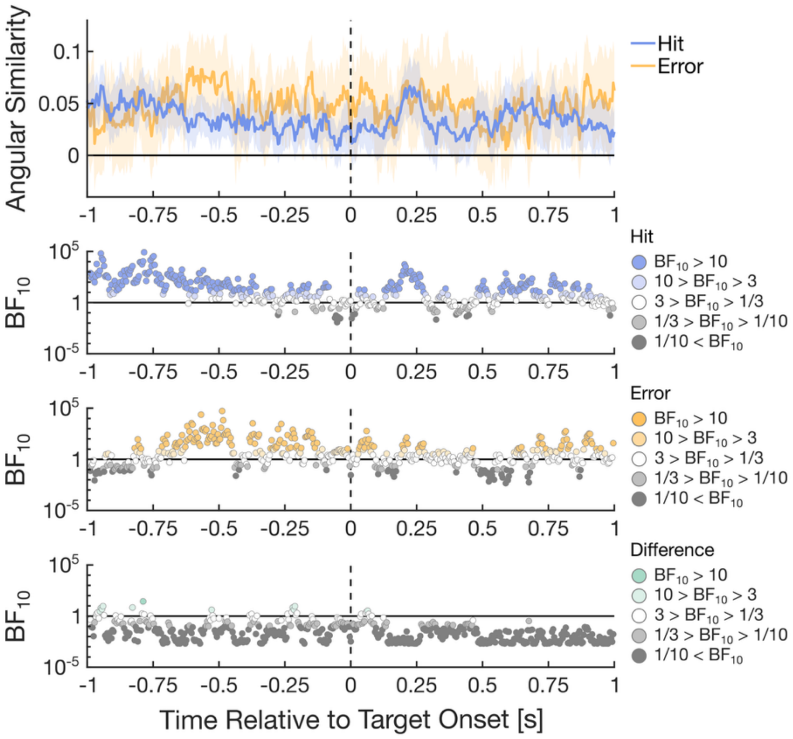


**Figure S3. Outcome-dependent time-resolved angular similarity.** Angular similarity (decoding performance) between the estimated and true dot position over time during hit and error (miss + guess) trials, relative to target onset. Shading denotes 95% confidence intervals ($N = 27$). Circular grand-averaged estimates can be seen in Fig. 5A of the main text. The top two Bayes factor subplots quantify one-tailed evidence for above-chance angular similarity over time (chance equals zero). The bottom Bayes factor subplot quantifies two-tailed evidence for differences in angular similarity between hit and error trials after controlling for trial numbers and physical stimulus characteristics (i.e., target position and stimulus motion direction).
